# EthoPACER estimates the 3D scene state of interacting mice under physical constraints

**DOI:** 10.64898/2026.12.16.774522

**Authors:** Ke Chen, Kexin Sun, Jiemeng Zou, Fanhao Dai, Zihui Yao, Zhenyong Li, Kang Huang

## Abstract

Quantifying social behavior helps characterize neural circuit function, psychiatric disease models and pharmacological responses. However, fine-grained measurements in freely moving groups require reconstructing each animal’s 3D posture and maintaining its identity across frequent close contact and mutual occlusion. When animals huddle, cross or climb over one another, occlusion can cause markerless tracking systems to swap identities or misidentify body parts. Here we present EthoPACER, an online framework that estimates the 3D scene state from five synchronized camera views to track each animal’s 3D pose and identity in a calibrated arena. Predicted 3D skeletons constrain cross-view keypoint association, and in five-mouse groups projected predictions also constrain view-level matching before final triangulation. Candidate 3D poses are scored by confidence-weighted reprojection error, motion continuity and agreement with individual body dimensions, while an interaction-aware filter downweights uncertain observations during close contact. Weak markers worn on each mouse provide intermittent, time-invariant identity cues. Across ten five-mouse clips, 2D tracking IDF1 reached 90.24%. Across six 3D test clips, mean 3D joint errors were 3.27 mm for two mice and 7.23 mm for five mice. On consumer-grade hardware, EthoPACER processed more than 30 synchronized five-view frames per second in both group sizes while continuously outputting individual 3D poses and identities, enabling quantitative phenotyping of naturalistic social behaviors and potentially supporting closed-loop neurobehavioral experiments.

## Introduction

Social interaction is one of the core components of animal behavior^1,2^, and quantifying it precisely is essential for understanding brain function, neuropsychiatric disorders and pharmacological effects^3–6^. Rapid advances in deep learning are transforming behavioral research^7–11^ and have been widely applied to quantitative 3D pose and kinematic analysis^12–17^, behavioral motif discovery^18,19^ and joint neurobehavioral analysis^20^. Among these tools, deep-learning pose estimation methods represented by DeepLabCut^21^ rapidly and accurately localize anatomical keypoints from images, achieving near-human performance^21–23^. Meanwhile, diverse technical approaches have emerged in multi-animal tracking^24–29^, achieving major breakthroughs in automated group-behavior recording^30,31^ and quantitative social behavior mapping and analysis^19,32–34^. However, in dense interactive scenarios involving frequent contact and mutual occlusion, real-time multi-animal 3D pose reconstruction and stable identity tracking remain challenging^20,32,33^.

During dense multi-animal social interactions, both markerless and strong-marker tracking systems face practical challenges^27,31,35,36^. Markerless tracking systems primarily rely on image-plane appearance features, spatial proximity or short-term motion continuity for identity association^24,28,29^. When animals huddle together, mutual overlap obscures these visual cues^25,26^, while barbering and injuries from fighting can further alter an animal’s appearance over time^37,38^. Consequently, markerless systems often require manual post-hoc correction, which becomes time-consuming over extended recordings^35^; given the homogeneous appearance of inbred conspecifics, even manual inspection cannot reliably distinguish individual identities in some scenarios^26^. In strong-marker approaches, bleached and dyed fur patterns gradually fade with hair growth and may require reapplication over long recordings^31,36^. Recording with multiple synchronized cameras provides complementary perspectives that capture landmarks occluded in individual views^12–14,20^. However, when using conventional multi-view geometric 3D reconstruction, cross-view matching errors readily misassociate keypoints from different individuals, causing 3D keypoint stretching or collapse and spatial outliers^39–41^; conversely, 3D pose estimation networks typically require extensive annotated multi-view training data^42^. Furthermore, pipelines that rely on offline post-processing for identity association and trajectory optimization cannot run in real time^31^, making them unable to support closed-loop behavioral feedback paradigms^43^.

In autonomous driving, 3D multi-object trackers use motion predictions to associate detections across frames^44,45^, and in multi-camera tracking predicted 3D trajectories help reconnect detections to existing tracks after occlusion^46^. Cross-view human pose trackers apply a related principle at the level of individual joints, using predicted 3D joint locations to match detections across cameras^47^. Character animation systems in computer graphics and game engines represent characters as articulated bodies^48^ and model their interactions with 3D scene geometry^49^, while physics-based motion reconstruction uses body and contact constraints to improve the plausibility of 3D human poses estimated from video^50–52^. Geometric body models fitted to depth data and keypoints have also been used to track interacting mice during close contact^20^. Together, these approaches motivated us to combine physical constraints with motion-state prediction when matching observations across views.

Here we present EthoPACER, a real-time multi-view 3D reconstruction and tracking framework for reconstructing 3D poses and tracking individuals during close social interactions. To address identity confusion and cross-view matching errors under dense occlusion, EthoPACER combines weak markers worn on each mouse with a persistent 3D state for each animal in a calibrated arena; such weak markers, exemplified by lightweight ear tags of distinct color or shape, supply intermittent, time-invariant identity cues when visible and are implemented here as lightweight colored ear tags on the right ear. Together, the calibrated arena geometry and the persistent animal states form the 3D scene state. Predictions from these states constrain cross-view keypoint association, and candidate 3D poses are scored by confidence-weighted reprojection error, motion continuity and agreement with individual body dimensions. An interaction-aware filter adjusts observation weights according to measurement quality and close-contact risk during the state update, enabling online processing on consumer-grade hardware without manual post-hoc identity correction. We compared EthoPACER with maDLC^26^, SLEAP^25^ and s-DANNCE^33^ on manually annotated two- and five-mouse recordings, evaluating keypoint localization, identity preservation and body-dimension stability, and then used the reconstructed poses to measure individual posture and inter-animal geometry.

## Results

### Predicted 3D states constrain cross-view association

EthoPACER tracks interacting mice in real time using synchronized images from one overhead camera and four side cameras together with persistent 3D animal states and individual weak markers (Fig. 1a). In each frame, a pose estimation model predicts 2D keypoints and confidence scores in each view, while colored tags on the right ear serve as weak markers that provide intermittent identity cues when visible.

**Fig. 1.**
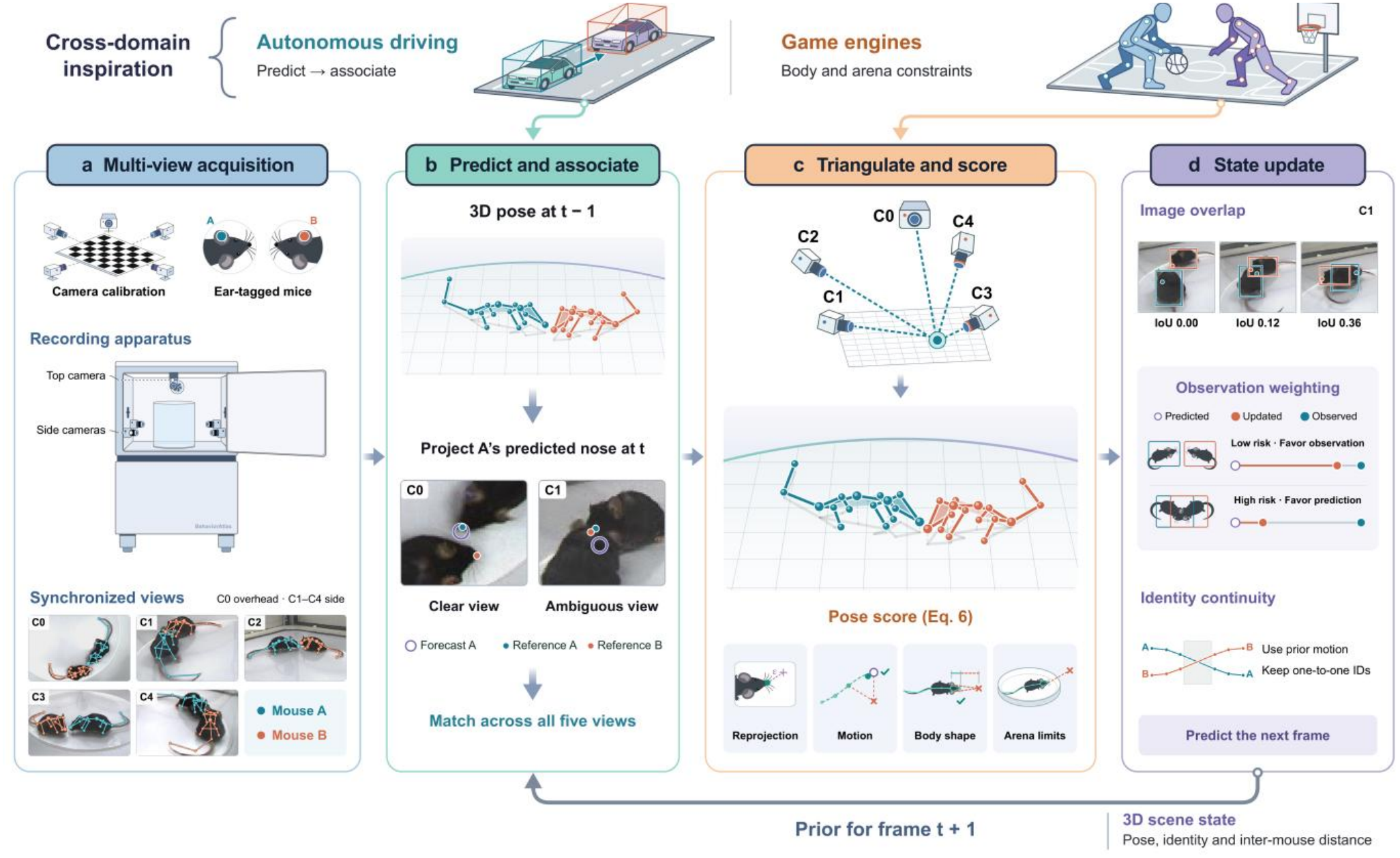
Estimating the 3D scene state with EthoPACER. The upper insets illustrate motion prediction in autonomous driving and body and arena constraints in game engines. **a**, Multi-view acquisition. Five synchronized cameras record mice wearing colored tags on their right ears inside the recording chamber, with overhead camera C0 and side cameras C1 to C4 calibrated using a checkerboard target. **b**, Prediction and cross-view association. Two mice illustrate the projection principle used for five-mouse matching after propagating 3D poses from frame t − 1 to frame t. The open circle labeled Forecast A marks the projected prediction for mouse A’s nose, and filled dots mark the reference nose positions of mice A and B, which are easier to distinguish in clear view C0 than in ambiguous view C1. **c**, Triangulation and pose scoring. Candidate matches across views C0 to C4 are triangulated into 3D skeletons and evaluated under Eq. 6 across reprojection error, motion continuity, body shape and optional arena limits, with the arena floor constraint applied upon export to arena coordinates. **d**, State update. In view C1, the intersection over union of the example box pairs increases across the three frames from 0.00 to 0.12 and 0.36. The weighting schematic shows how higher interaction risk reduces the weight on uncertain observations, while motion predictions and one-to-one assignment help maintain identity continuity. The updated 3D scene state provides each mouse’s 3D pose and identity and supplies the prior for frame t + 1, with inter-mouse distances calculated from the reconstructed poses.

Each animal’s persistent 3D state includes its body center, heading, translational and angular velocities, state uncertainty, most recent skeleton, individual body dimensions and accumulated identity evidence. At frame *t*, the tracker predicts each skeleton from the state at *t* − 1 to constrain cross-view association. For two mice, it compares candidate 3D reconstructions with the predicted skeletons; for five mice, it also projects the predictions into each view to constrain matching as views are added (Fig. 1b). Candidate matches are triangulated and scored by confidence-weighted reprojection error, motion continuity and agreement with individual body dimensions (Fig. 1c). When mice approach one another or overlap in an image, an interaction-aware filter reduces the weight on uncertain observations, and the updated state provides the prior for frame *t* + 1 (Fig. 1d).

### Three-dimensional pose, identity and body geometry

We evaluated 3D pose and body morphology in EthoPACER and the 3D pose estimation network s-DANNCE^33^ across six test clips comprising 1,320 synchronized frames, or 2,640 animal-frames, from two-mouse clips 2M-5 and 2M-7, and 239 synchronized frames, or 1,195 animal-frames, from five-mouse clips 5M-1, 5M-2, 5M-9 and 5M-10. s-DANNCE received reference 3D animal centers for this evaluation.

Across all test frames, EthoPACER achieved a mean per-joint position error (MPJPE) of 3.27 mm for two mice and 7.23 mm for five mice, whereas s-DANNCE had mean errors of 13.04 mm and 26.16 mm, respectively (Fig. 2a). Across 3D distance tolerances, EthoPACER reached a PCK3D at 10 mm of 97.69% for two mice and 80.15% for five mice, compared with 48.30% and 7.71% for s-DANNCE (Fig. 2b).

**Fig. 2.**
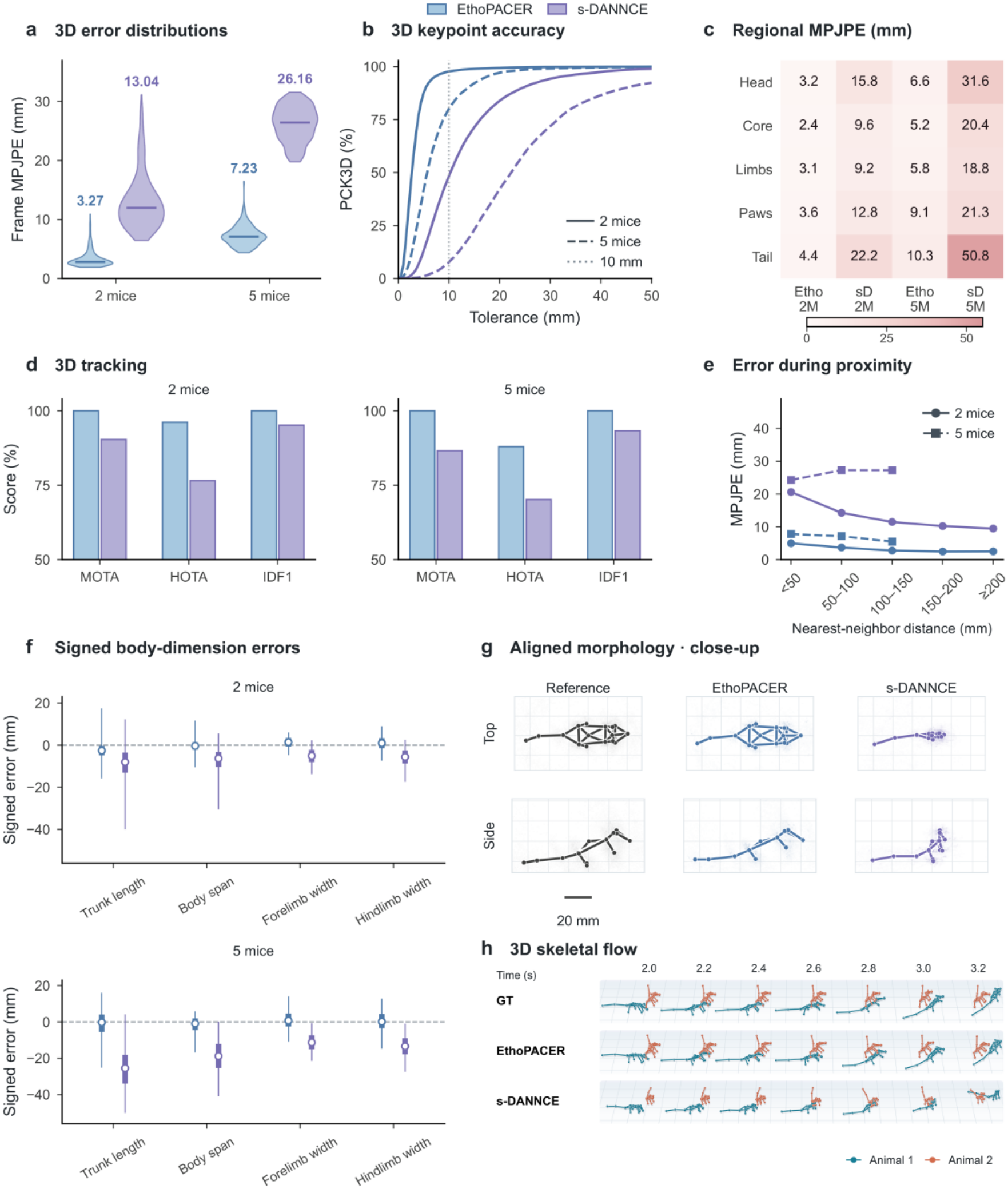
3D landmark accuracy, centroid trajectories and body geometry. For s-DANNCE, 3D input volumes were centered on reference animal centroids. Analyses in **a**–**f** cover six test clips with 1,320 two-mouse and 239 five-mouse synchronized frames, corresponding to 2,640 and 1,195 animal-frames, respectively. **a**, Violin plots of frame-wise MPJPE. Horizontal lines mark medians and numbers indicate means. **b**, PCK3D across 3D distance thresholds. Solid and dashed lines denote two and five mice, respectively. The vertical dotted line marks 10 mm. **c**, MPJPE for five anatomical regions. **d**, Pooled 3D tracking scores based on centroid distance for two mice on the left and five mice on the right. **e**, Mean 3D joint error by distance to the nearest neighbor. Circles and squares denote two and five mice, respectively. **f**, Signed errors in body dimensions for two mice above and five mice below. Errors equal predicted minus reference dimensions. White points mark medians, thick vertical bars span the interquartile range and thin vertical lines span the observed range. **g**, Enlarged top and side views of 3D keypoint clouds and mean skeletons centered on the back and aligned by heading. The analysis includes 1,076 five-mouse animal-frames with a reference nearest-neighbor distance below 100 mm. Scale bar, 20 mm. **h**, Sequential 3D skeletons of two interacting mice in clip 2M-7, sampled every 0.2 s from 2.0 to 3.2 s. The rows compare manual ground truth labeled GT with EthoPACER and s-DANNCE predictions. Skeleton colors identify individual mice.

EthoPACER reduced 3D reconstruction error across all five anatomical regions in both group sizes (Fig. 2c). For two mice, regional MPJPE in EthoPACER ranged from 2.40 mm at the core to 4.37 mm at the tail. For five mice, regional errors ranged from 5.24 mm at the core to 10.31 mm at the tail. Errors in s-DANNCE were largest along the tail, reaching 22.23 mm for two mice and 50.84 mm for five mice.

For 3D tracking, we scored body centers calculated from the reconstructed neck, back and tail-base keypoints (Fig. 2d). EthoPACER achieved 100% MOTA and IDF1 in both group sizes, with HOTA of 96.18% for two mice and 87.94% for five mice. For s-DANNCE, MOTA, HOTA and IDF1 were 90.38%, 76.55% and 95.19% for two mice, and 86.61%, 70.19% and 93.31% for five mice.

Stratifying 3D joint error by the distance to the nearest neighbor quantified reconstruction accuracy as a function of physical proximity (Fig. 2e). In two-mouse recordings, MPJPE within 50 mm of a neighbor was 4.98 mm for EthoPACER and 20.61 mm for s-DANNCE, decreasing to 2.50 mm and 9.46 mm at inter-animal separations of at least 200 mm. In five-mouse recordings, where animals remained within 150 mm of a neighbor, EthoPACER maintained mean errors between 5.49 and 7.80 mm across distance bins, compared with 24.29 to 27.29 mm for s-DANNCE.

Signed errors across four anatomical dimensions quantified distortion in reconstructed body morphology across the test clips (Fig. 2f). In five-mouse recordings, s-DANNCE exhibited systematic skeletal contraction, with a mean trunk-length bias of −25.33 mm and a mean body-span bias of −19.20 mm. By contrast, EthoPACER had mean trunk-length and body-span biases of −0.69 mm and −1.49 mm, reducing five-mouse trunk-length mean absolute error (MAE) from 25.35 mm to 3.72 mm, body-span MAE from 19.20 mm to 2.18 mm, forelimb-width MAE from 11.15 mm to 2.52 mm and hindlimb-width MAE from 13.41 mm to 2.91 mm. Back-centered, heading-aligned 3D keypoint clouds and mean skeletons during close contact illustrate how EthoPACER preserved realistic body morphology, whereas s-DANNCE reconstructions contracted toward the body center (Fig. 2g). In the illustrated continuous interaction sequence, EthoPACER maintained smoother 3D skeletal progression, whereas s-DANNCE showed greater temporal jitter and limb distortion (Fig. 2h). Additional close-contact examples are shown in Supplementary Fig. 1.

In the image-plane evaluation across all ten five-mouse clips, IDF1 was 90.24% for EthoPACER’s projected 3D tracks, compared with 63.20% and 45.30% for single-view maDLC and SLEAP tracks, respectively (Supplementary Fig. 2b).

### Posture and inter-animal geometry from the 3D scene state

In 3D coordinates, continuous traces of nose height and trunk pitch across clip 2M-5 followed manual reference kinematics during rearing and head-dipping for EthoPACER, whereas s-DANNCE trajectories showed high-frequency jitter and attenuated peak excursions (Fig. 3b). Across the six test clips, EthoPACER reduced nose-height MAE from 7.67 mm to 1.62 mm in two mice and from 11.15 mm to 4.41 mm in five mice. For the four 3D postural angles in five-mouse recordings, EthoPACER yielded MAEs of 3.60° for trunk pitch, 4.51° for body heading, 12.97° for spine angle and 19.39° for upper-body angle, compared with 23.08°, 57.29°, 18.62° and 53.83° for s-DANNCE (Fig. 3f,g). In two-mouse recordings, 3D angular MAEs ranged from 1.64° to 5.29° for EthoPACER and from 8.24° to 24.90° for s-DANNCE.

**Fig. 3.**
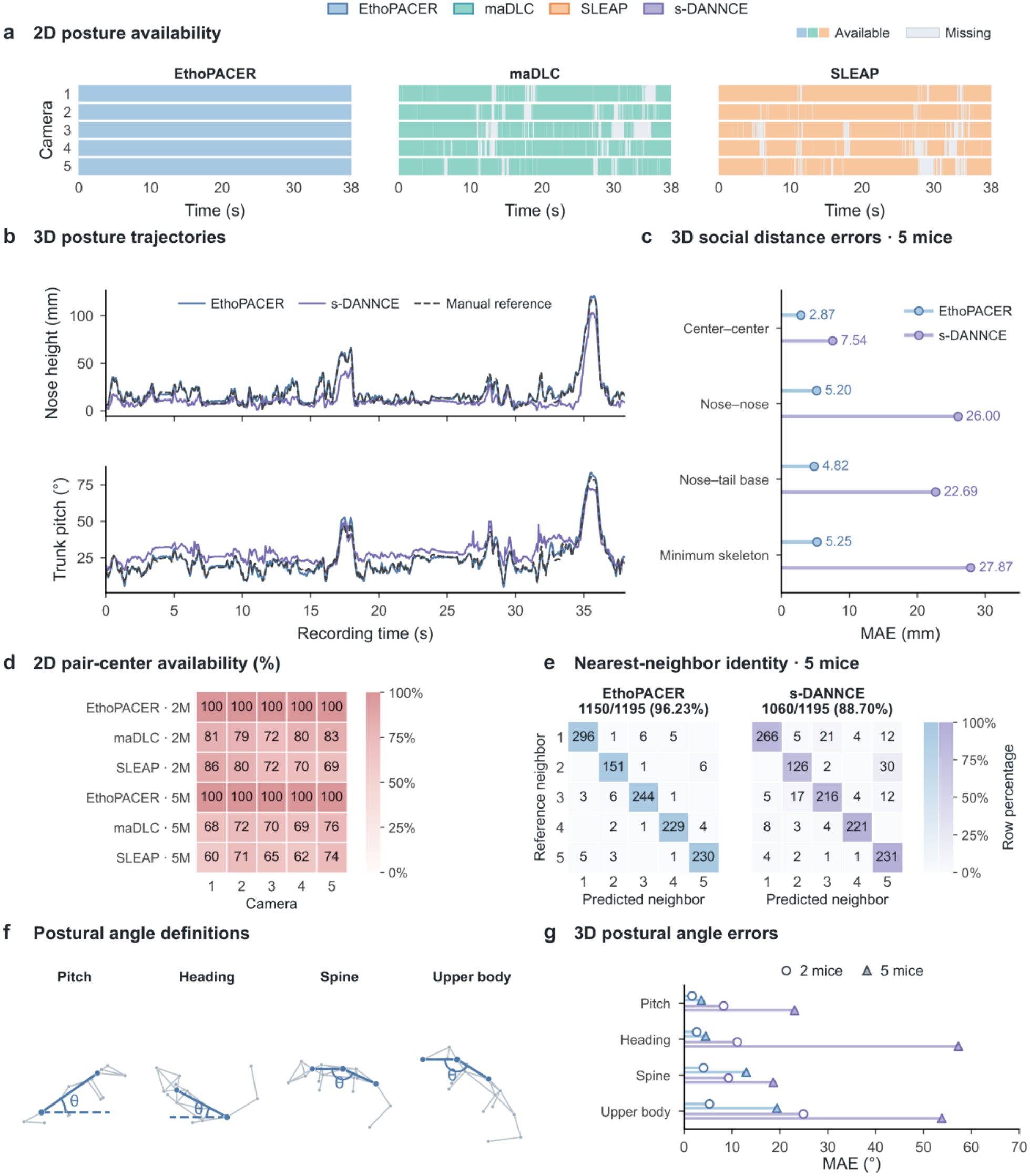
Posture and inter-animal geometry from 2D and 3D pose estimates. **a**, Availability over time of the 2D upper-body angle defined by the nose, neck and back of animal 1 in all five camera views of clip 2M-5, which spans 38 s and 1,140 frames. From left to right, the plots show EthoPACER, maDLC and SLEAP. Colored and gray bars mark available and missing measurements, respectively. **b**, Continuous 3D nose-height and trunk-pitch trajectories for animal 1 in clip 2M-5. Dashed gray traces indicate manual reference annotations. **c**, Mean absolute errors in pairwise 3D social distances across 2,390 unordered pair-frames per method in five-mouse recordings. **d**, Percentage of available 2D center-to-center distances by camera view, method and group size across 6,600 two-mouse and 11,950 five-mouse unordered pair-camera-frames. **e**, Confusion matrices for 3D nearest-neighbor identification across 1,195 five-mouse focal animal-frames. Numbers indicate focal animal-frame counts and shading indicates row percentages. **f**, Definitions of 3D trunk pitch, body heading, spine angle and upper-body angle on a reference skeleton. **g**, Mean absolute errors in 3D postural angles across 2,640 two-mouse and 1,195 five-mouse animal-frames. Circles and triangles denote two and five mice, respectively.

In 3D space, EthoPACER identified the nearest neighbor in 1,150 of 1,195 five-mouse focal animal-frames, reaching 96.23%, compared with 1,060 of 1,195 focal animal-frames, or 88.70%, for s-DANNCE (Fig. 3e). Across all five-mouse pairs, EthoPACER also reduced 3D center-to-center, nose-to-nose, nose-to-tail-base and minimum inter-skeleton distance MAEs to 2.87, 5.20, 4.82 and 5.25 mm, compared with 7.54, 26.00, 22.69 and 27.87 mm for s-DANNCE (Fig. 3c).

Across the same six test clips, comprising 13,200 two-mouse and 5,975 five-mouse animal-camera observations, we evaluated measurement availability in the camera views. For the three-point upper-body angle defined by the nose, neck and back in five-mouse recordings, EthoPACER achieved 100% measurement availability with an MAE of 23.38°, whereas maDLC and SLEAP provided 83.50% and 83.46% availability with conditional MAEs of 19.55° and 30.50° on available observations. Across the 38 s recording 2M-5, maDLC and SLEAP experienced dropouts in upper-body angle across cameras 1 to 5 during crossovers and self-occlusion, whereas EthoPACER returned uninterrupted angle measurements in every view (Fig. 3a). In five-mouse recordings, 2D pairwise center-to-center distances were available for 100% of pair observations with EthoPACER, 71.05% with maDLC and 66.33% with SLEAP, with per-camera availability ranging from 68% to 76% for maDLC and from 60% to 74% for SLEAP (Fig. 3d).

### Online processing speed and frame-rate stability

The input rate was 30 Hz for two mice and 15 Hz after downsampling for five mice. We measured online throughput in synchronized five-view frames per second, abbreviated as FPS. On a single RTX 4090 GPU, EthoPACER processed two-mouse recordings at 36.4 FPS, or 27.5 ms per step (Fig. 4a), and five-mouse recordings at 43.5 FPS, or 23.0 ms per step (Fig. 4b), exceeding 30 Hz in both group sizes. Across the same recordings, maDLC ran at 13.7 and 13.6 FPS, SLEAP ran at 21.0 and 20.4 FPS, and s-DANNCE ran at 7.7 and 3.0 FPS, corresponding to 130.0 and 330.3 ms per step for s-DANNCE in two and five mice, respectively (Fig. 4a,b).

**Fig. 4.**
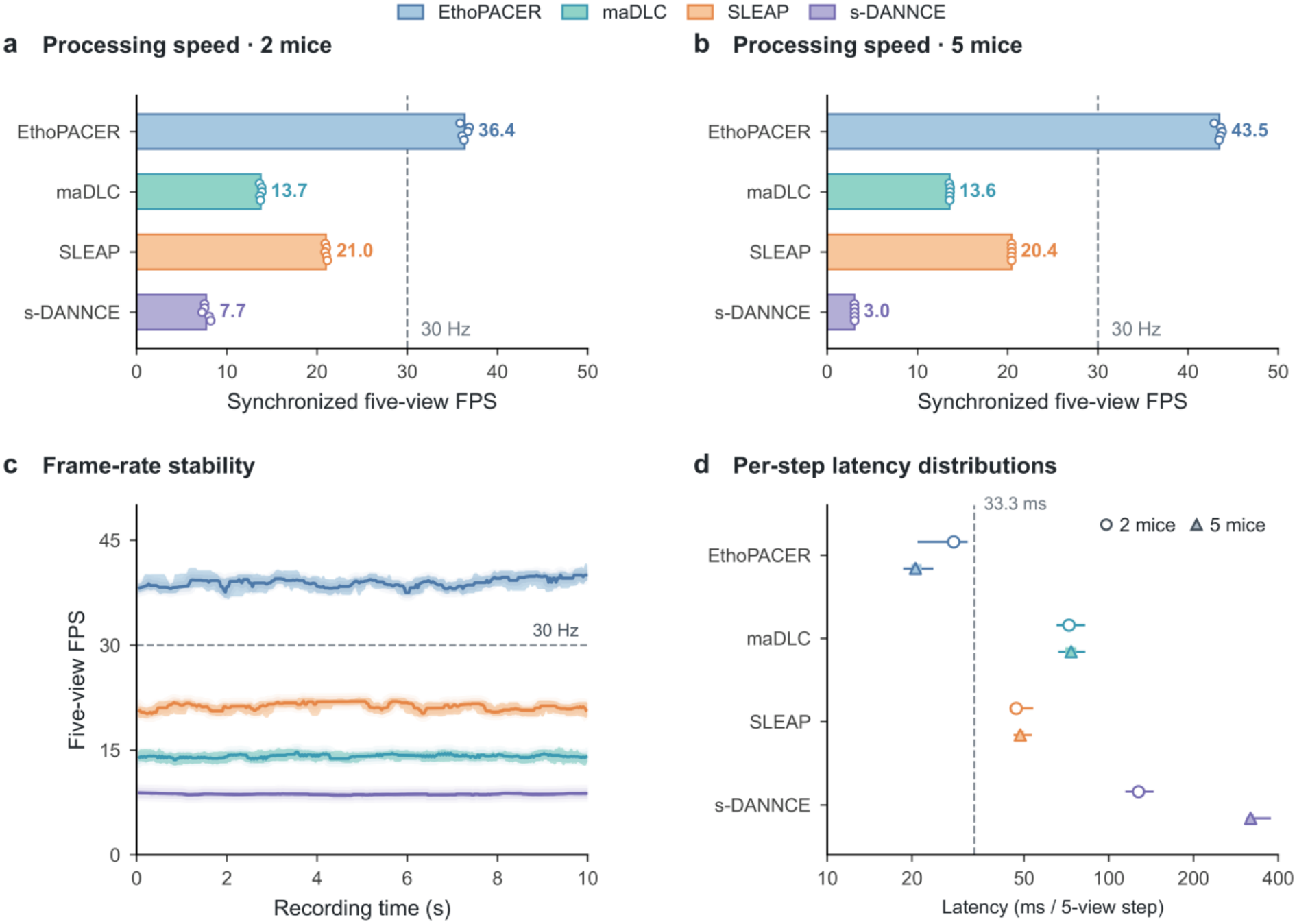
Throughput and processing time for online scene state updates. **a,b**, Online throughput of EthoPACER, maDLC, SLEAP and s-DANNCE in synchronized five-view frames per second for two mice in **a** and five mice in **b**. Each point represents one of five technical repetitions, with throughput calculated from the elapsed time for 5,850 two-mouse or 597 five-mouse steps. Bars indicate means and vertical dashed lines mark 30 Hz. Input rates were 30 Hz for two mice and 15 Hz after downsampling for five mice. **c**, Synchronized five-view frame rates over 298 steps in clip 2M-4 after omitting the first two steps for pipeline initialization. The 10.0 s clip contains 300 steps. Solid lines show the centered rolling median over 15 steps spanning 0.5 s, shaded bands show the interquartile range and the horizontal dashed line marks 30 Hz. **d**, Distributions of processing time in milliseconds per synchronized five-view step on a logarithmic time axis across 29,250 two-mouse and 2,985 five-mouse steps over five repetitions. Circles and triangles mark medians for two and five mice, respectively. Thick bars span the 25th to 75th percentiles and thin whiskers span the 5th to 95th percentiles. The vertical dashed line marks the 30 Hz processing budget of 1/30 s per step, labeled 33.3 ms.

In the 10.0 s recording 2M-4 comprising 300 synchronized steps, EthoPACER maintained a rolling median frame rate above 30 Hz across the displayed interval (Fig. 4c), with a median of 38.9 FPS and a range of 37.5 to 40.0 FPS, compared with 21.3 FPS and a range of 20.2 to 22.0 FPS for SLEAP, 8.7 FPS and a range of 8.5 to 8.9 FPS for s-DANNCE, and 14.1 FPS and a range of 13.6 to 14.7 FPS for maDLC. Across all 29,250 two-mouse and 2,985 five-mouse synchronized steps in the five benchmark repetitions (Fig. 4d), per-step processing time in EthoPACER had a median of 28.1 ms, an interquartile range of 26.9 to 29.2 ms and a 5th to 95th percentile range of 21.1 to 31.2 ms for two mice, and a median of 20.6 ms, an interquartile range of 19.9 to 21.6 ms and a 5th to 95th percentile range of 18.8 to 23.6 ms for five mice. At 30 Hz, the time budget is 1/30 s per step, approximately 33.3 ms; EthoPACER met this budget on 99.3% of two-mouse steps and 100.0% of five-mouse steps. By contrast, median per-step processing times for two and five mice were 46.9 and 48.5 ms for SLEAP, 72.2 and 73.5 ms for maDLC, and 127.6 and 319.1 ms for s-DANNCE, respectively (Fig. 4d).

## Methods

### Overall framework

EthoPACER estimates the 3D scene state online from five synchronized camera views by coupling multi-view projective geometry with persistent 3D animal states and individual weak markers. The 3D scene state combines fixed calibrated arena geometry with each mouse’s kinematics, state uncertainty, most recent 3D skeleton, individual body dimensions and accumulated identity evidence. At each time step, a pose estimation model extracts 2D keypoints and confidence scores from each view, while weak markers such as lightweight ear tags of distinct color or shape supply intermittent, time-invariant identity cues when visible. Predicted 3D skeletons constrain cross-view association in the 3D reconstruction coordinate frame, and candidate 3D poses are triangulated and scored by confidence-weighted reprojection error, motion continuity and individual body dimensions. An interaction-aware filter weights new observations by measurement quality and close-contact risk to update the animal states, which provide the priors for the next frame (Fig. 1). Upon export, 3D trajectories are transformed into calibrated arena coordinates and constrained to the arena floor.

Cross-view association and state filtering depend only on observations up to the current frame, updating 3D animal states online at each synchronized time step. Across all benchmark experiments, synchronized videos were recorded from five calibrated views at a spatial resolution of 848 × 480 pixels, with a frame rate of 30 Hz for two-mouse videos and a frame rate of 15 Hz after two-fold uniform temporal downsampling for five-mouse videos.

### Animals and recording environment

C57BL/6J mice aged 6 to 8 weeks were group-housed under a standard 12 h light/12 h dark cycle with ad libitum access to food and water, and all experimental procedures were approved by the Institutional Animal Care and Use Committee of Guangdong BayOne Biotech Co., Ltd. During behavioral sessions, freely moving mice were recorded in a circular open-field arena with a diameter of 30 cm surrounded by five synchronized cameras with overlapping fields of view. Each mouse wore a lightweight colored ear tag on the right pinna as the weak marker used in this study to provide intermittent, time-invariant identity cues.

### Multi-camera calibration

Intrinsic and extrinsic parameters for all five cameras were calibrated prior to behavioral recording using Zhang’s planar calibration method^53^ to establish a unified 3D arena coordinate frame. For camera *c* and keypoint *k*, perspective projection maps a homogeneous 3D point to homogeneous image coordinates *p*_c,k_ up to scale *s* as given by (1):

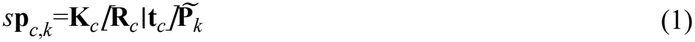

### Animal pose estimation

In each camera view, a neural pose estimation model predicted 16 body keypoints^18^ and their confidence scores. Separate models for two- and five-mouse recordings were trained on manually annotated frames using the same training and validation splits as the 2D baseline methods.

When a camera view detected fewer mice than the group size, available detections were matched to the previous frame’s keypoints in that view when available, while missing slots received zero confidence and did not contribute to triangulation.

### Multi-view geometry and candidate reconstruction

Calibrated multi-view projective geometry^39^ and direct linear triangulation^40^ were used to reconstruct each 3D keypoint from at least two camera views with confidence scores of 0.1 or higher. Cross-view assignments were enumerated for two mice and solved sequentially across views via linear assignment^54^ for five mice. For a candidate 3D skeleton *P*, confidence-weighted mean reprojection errors were summed across valid camera views *c* ∈ *C* as defined in (2), where *K*_c_ denotes keypoints in view *c* with confidence *q*_c,k_ > 0.1 (requiring at least two keypoints per view and at least two valid views), *w*_c,k_ = clip(*q*_c,k_, 0, 1)^2^, and *d*_c,k_ = min(∥*u*_c,k_ − *π*_c_(*P*_k_)∥_2_, 100) in pixels, with *u*_c,k_ denoting the detected 2D pixel coordinates:

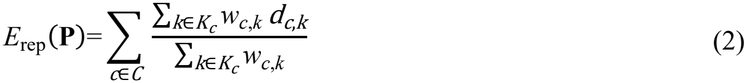

### Persistent animal state representation and prediction

Each tracked individual is represented by a persistent 3D state comprising its body-center coordinates, 3D translational velocity, horizontal heading angle, angular velocity and associated state covariance, together with its most recent accepted 3D skeleton, individualized morphological statistics and accumulated identity evidence. At frame *t*, the kinematic state vector is defined by (3):

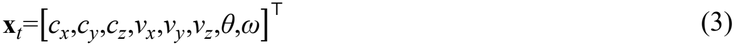

Prior to incorporating observations at frame *t*, the kinematic state is propagated forward using a constant-velocity state-transition model^55^ with process noise covariance scaled by recent movement speed. With state transition matrix *F* and state covariance *P*, the prior prediction step is given by (4):

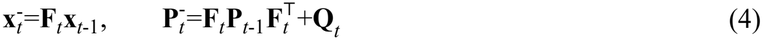

When matching reconstructed 3D poses to active tracks, kinematic compatibility between an observed and predicted 3D body center (including heading when available) is gated and scored using the Mahalanobis distance *d*_M_, whose square is defined in (5):

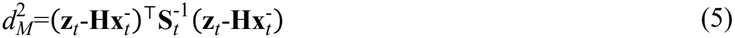

where *S*_t_ denotes the innovation covariance combining prior state uncertainty and current observation noise covariance^55^, with heading residuals wrapped to [−π, π) when heading is included.

### Prediction-constrained multi-view association and 3D update

At each frame, each animal’s last accepted 3D skeleton is translated to its predicted body center and rotated by the predicted heading change when available. For two mice, candidate cross-view assignments are triangulated and matched one to one against the predicted 3D skeletons. For five mice, projected 3D predictions constrain detection matching in the highest-quality anchor view once tracks are initialized, and detections from each additional view are incorporated sequentially by trial triangulation and comparison against the corresponding predicted state before final triangulation across all contributing views.

Candidate 3D poses during cross-view association are compared under the composite cost function summarized in (6), which combines multi-view reprojection error, motion continuity and individualized body morphology with an optional penalty for violations of configured arena bounds:

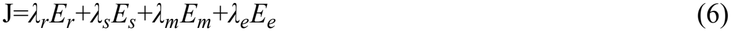

where *E*_r_ is the reprojection error in (2), evaluated across views containing at least two keypoints above the confidence threshold; *E*_s_ measures deviations from the predicted body center, 3D skeleton shape and heading, and in the five-mouse solver additionally includes confidence-weighted 2D distance to the projected prediction with prediction-term weights increased under elevated interaction risk; *E*_m_ measures deviations from learned individual bone lengths, body span, transverse widths, body radius and skeletal envelope, while nearly coincident torsos receive an additional penalty during two-mouse assignment scoring and weaker duplicate reconstructions are suppressed after triangulation for five mice; and *E*_e_ penalizes keypoints outside configured arena bounds in reconstruction coordinates. Because these reconstruction-frame bounds were left unset in our benchmark recordings, *E*_e_ was zero during online scoring. Upon export, trajectories were transformed into calibrated arena coordinates; if the lowest of the neck, back and tail-base keypoints lay more than 0 mm and at most 25 mm below the floor, the skeleton was shifted upward until that keypoint reached the floor, and any remaining negative keypoint heights were set to zero.

### Individualized morphology and physical plausibility

Each persistent representation updates individualized morphological priors online from high-confidence frames in which the animal is spatially isolated. Learned morphological parameters include longitudinal segment lengths along the head-to-tail axis, overall 3D body span and anterior and posterior transverse widths, stored independently for each individual.

Transverse anterior and posterior widths are evaluated in an egocentric coordinate frame aligned with the instantaneous heading of the animal. Candidate skeletons exhibiting contraction, elongation or keypoints outside the learned body envelope are downweighted or rejected, and low-confidence keypoints are regularized toward anatomically valid positions relative to the trunk.

Local appendage kinematics are constrained in body-centric coordinates after subtracting whole-body translation and yaw rotation, using region-specific bounds on keypoint velocity, acceleration and jerk for the torso, head, paws and distal tail segments.

### Interaction-aware observation uncertainty

When animals huddle or climb over one another, image-plane overlap increases the risk of cross-individual keypoint contamination. EthoPACER estimates an interaction risk score from 2D detection-box proximity and overlap together with 3D inter-animal distance, and combines this risk with observation quality to modulate the measurement noise covariance for body center and heading during state filtering. The observation covariance at frame *t* is parameterized in (7) as:

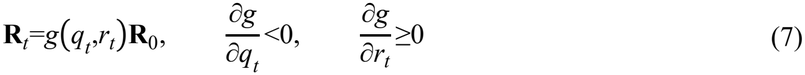

where *q*_t_, clipped to 0.08 to 1, denotes observation quality and *r*_t_, ranging from 0 to 1, denotes interaction risk, with the scaling function *g* decreasing monotonically with *q*_t_ and nondecreasing with *r*_t_ so that interaction risk inflates variance most when observation quality is low. During high-risk contact bouts, online updates to individualized morphology statistics are paused, new ear-tag classifications are downweighted, and individual identities are maintained across active 3D tracks through accumulated identity evidence, one-to-one bipartite assignment and 3D kinematic continuity.

### Benchmark datasets and ground-truth annotation

We evaluated tracking and pose reconstruction across 18 multi-view recordings comprising eight two-mouse clips, 2M-1 to 2M-8, and ten five-mouse clips, 5M-1 to 5M-10, captured across five synchronized cameras. The two-mouse dataset spanned 6.0 to 58.0 s per clip, totaling 195.0 s and 5,850 synchronized multi-view frames, corresponding to 11,700 animal-frames and 187,200 annotated 3D joint coordinates. The five-mouse dataset spanned 2.53 to 6.13 s per clip, totaling 39.80 s and 597 synchronized multi-view frames, corresponding to 2,985 animal-frames and 47,760 annotated 3D joint coordinates. Every animal in every frame was manually annotated in 2D and 3D with consistent individual identity labels across the 16 keypoints.

### Comparison methods

For 2D baseline comparisons, SLEAP v1.6.5 with sleap-nn v0.3.3 was trained independently on the two- and five-mouse datasets using bottom-up U-Net architectures^56^ on identical training and validation splits, optimized with Adam^57^ at a learning rate of 1 × 10^−4^, a batch size of 4 and an input image scale of 0.5 for up to 100 epochs, with at least 200 updates per epoch, a random seed of 20260906 and early stopping after 10 epochs without validation-loss improvement. Peak and part-affinity-field thresholds were selected on the validation sets. Multi-animal DeepLabCut v3.0.1 was trained on the same data splits using PyTorch DEKR-W18 bottom-up networks^58^ for 50 epochs with batch sizes of 8 for two-mouse recordings and 4 for five-mouse recordings. EthoPACER, SLEAP and maDLC all used the same 2,400 training images and 600 validation images for two mice, and 542 training images and 136 validation images for five mice. Counts refer to annotated images from individual camera views.

For 3D baseline comparisons, we trained and evaluated the official s-DANNCE implementation^33^ using its social volumetric architecture and the 16-keypoint skeleton definition. In the two-mouse benchmark, models were trained on 400 frames sampled uniformly from clips 2M-1, 2M-2, 2M-3, 2M-4 and 2M-8, validated on 100 frames from clip 2M-6 and evaluated on a held-out test set of all 1,320 frames from clips 2M-5 and 2M-7. In the five-mouse benchmark, models were trained on all 291 frames from clips 5M-3 to 5M-7, validated on 157 frames comprising the 67 frames of clip 5M-8 and an additional 90-frame validation recording outside the 10-clip benchmark set, and evaluated on a held-out test set of all 239 frames from clips 5M-1, 5M-2, 5M-9 and 5M-10. Models were trained for 40 epochs at native voxel resolution, and the checkpoint achieving the lowest validation MPJPE across five-epoch intervals was selected for test inference. During test inference, 3D bounding volumes were centered on the reference 3D animal centroids to evaluate 3D pose reconstruction on matched animal volumes.

### Evaluation metrics

Pose estimation accuracy was evaluated in 3D by MPJPE in millimeters and PCK3D across millimeter distance thresholds, and in 2D by conditional Euclidean pixel error over matched visible predictions and PCK2D over all annotated keypoints after matching instances via the Hungarian algorithm^54^. Multi-object tracking accuracy was evaluated using the TrackEval suite across MOTA^59^, HOTA^60^ and IDF1^61^, with MOTA and IDF1 computed at a 0.5 similarity threshold and HOTA averaged across thresholds from 0.05 to 0.95. Tracking similarity was defined in 2D by 16-keypoint bounding-box intersection over union, and in 3D by linear distance decay from 1 at 0 mm to 0 at 40 mm between body centers calculated as the coordinate-wise median of the neck, back and tail-base keypoints.

### Computational software and hardware

All tracking and runtime benchmarks were executed on a workstation running Windows 11 with an Intel Core i9-13900K CPU, 64 GB of RAM and a single NVIDIA GeForce RTX 4090 GPU. EthoPACER was implemented in Python using PyTorch 2.4.1 with CUDA 12.4. For baseline comparisons, maDLC used DeepLabCut 3.0.1 with PyTorch 2.14.0 and CUDA 12.6, SLEAP used sleap-nn 0.3.3 with PyTorch 2.11.0 and CUDA 12.8, and s-DANNCE ran in Ubuntu 22.04 under WSL2 with PyTorch 2.11.0 and CUDA 12.8.

### Statistics

Quantitative results are summarized using descriptive statistics, including the mean, median, interquartile range and 5th to 95th percentile range. Error distributions were evaluated using Gaussian kernel density estimation with a bandwidth factor of 0.34 for both 2D and 3D analyses, and exact sample sizes are reported in the main text and figure legends.

## Discussion

Quantifying social behavior in freely moving groups requires accurately reconstructing 3D poses and tracking individual identities during close physical contact^25,26,32,33^. Prior multi-animal tracking studies have addressed markerless identity tracking^25,26,35^, physical animal marking^31,36^, multi-view 3D surface or pose capture^32,41^ and 3D pose network training^33,42^. EthoPACER draws on motion-predicted association from autonomous-driving 3D multi-object tracking^44–46^ and cross-view human pose tracking^47^, articulated body-and-scene representations from character animation^48,49^, and body- and physics-constrained pose estimation in humans^50–52^ and interacting mice^20^ to estimate a 3D scene state at each frame. Predicted 3D skeletons constrain cross-view association, candidate poses are scored by reprojection error, motion continuity and individual body dimensions, and an interaction-aware filter regulates observation weights according to measurement quality and close-contact risk. Ear tagging is an established laboratory identification method^36^; using a colored tag on each mouse’s right ear as a weak marker, EthoPACER required no manual post-hoc identity correction across our recordings, whereas mean 3D joint error for s-DANNCE^33^ was 4.0-fold higher in two mice and 3.6-fold higher in five mice (Fig. 2a).

Representing identity-resolved skeletons in a shared arena coordinate system allows posture within each animal and distances between animals to be measured continuously from the same trajectories. Across the five-mouse test clips, EthoPACER estimated nose-to-nose distance with a mean absolute error of 5.20 mm and identified the nearest neighbor correctly in 96.23% of focal animal-frames (Fig. 3c,e). In five-mouse recordings, EthoPACER returned a 2D upper-body angle for every observation. Continuous 3D trajectories of posture, relative orientation and inter-animal proximity under occlusion can serve as inputs for supervised behavioral classification^62^, unsupervised discovery of subsecond behavioral motifs^19,63^ and low-dimensional behavioral embedding^18,64–66^. These trajectories could also help align social kinematics with neural recordings^5,20^, quantify behavioral phenotypes in disease models^6,33^ and study group social dynamics^1,5,20^. Furthermore, because EthoPACER updates the scene state online at more than 30 synchronized five-view frames per second on a single RTX 4090 in both group sizes (Fig. 4a,b), online pose estimates could help trigger closed-loop behavioral feedback^43^ during social interactions^34^.

Our study also has several limitations in its current scope and implementation. First, our benchmarks were conducted in a calibrated circular open field using two- and five-mouse groups wearing right-ear tags, and performance in larger collectives, enclosures with physical obstacles or completely unmarked animals remains to be evaluated. Second, when severe occlusion leaves few views with reliable observations, greater reliance on the motion prediction can smooth abrupt changes in posture. Finally, although online processing exceeded 30 synchronized five-view frames per second on the tested workstation, closed-loop experiments depend on the end-to-end delay from camera exposure to hardware trigger delivery, which remains to be measured directly.

## Author contributions

K.H. and K.C. conceived, designed and implemented the framework; K.C. performed the experiments and data analysis; K.S., F.D., Z.Y. and Z.L. collected the experimental data; K.S. manually annotated the experimental data; K.H. and K.C. wrote the manuscript; J.Z. refined and optimized the figures; and K.H., K.C. and J.Z. discussed the results and revised the manuscript.

## Supplementary results and figures

### Multi-view pose estimates during close contact

We illustrate how each method handles inter-animal overlap during close contact among multiple animals in a two-mouse crossover at frame 856 of clip 2M-5 (Supplementary Fig. 1a) and a five-mouse aggregation at frame 15 of clip 5M-1 (Supplementary Fig. 1b). Across both scenarios, EthoPACER reconstructed the complete 3D skeletons of all interacting mice and aligned most closely with the manually annotated ground truth.

### Two-dimensional pose and tracking accuracy

We evaluated 2D multi-animal tracking and keypoint localization on a benchmark of eight two-mouse clips and ten five-mouse clips recorded across five synchronized camera views, totaling 5,850 and 597 synchronized frames, respectively. Across both group sizes, we compared the image-plane trajectories of EthoPACER with SLEAP^25^ and maDLC^26^.

EthoPACER achieved the highest MOTA, HOTA and IDF1 scores in both social group sizes (Supplementary Fig. 2a,b). In two-mouse recordings, EthoPACER reached 96.81% MOTA, 80.83% HOTA and 98.41% IDF1, compared with 83.55%, 66.27% and 79.84% for maDLC and 68.58%, 60.92% and 75.24% for SLEAP.

Performance differences widened in five-mouse recordings, where frequent huddling and multi-body crossovers caused severe image-plane overlap. In the five-mouse group, EthoPACER maintained 80.52% MOTA, 72.42% HOTA and 90.24% IDF1, whereas maDLC dropped to 47.39% MOTA, 49.33% HOTA and 63.20% IDF1, and SLEAP fell to 1.69% MOTA, 40.54% HOTA and 45.30% IDF1.

Across pixel tolerances above 6 pixels, EthoPACER localized a higher fraction of all annotated keypoints than either baseline in both group sizes (Supplementary Fig. 2c). At a 10-pixel tolerance, PCK2D (PCK10) reached 90.52% for EthoPACER in two-mouse recordings, compared with 80.58% for maDLC and 76.82% for SLEAP. In five-mouse recordings, PCK10 was 68.81% for EthoPACER, compared with 58.55% for maDLC and 45.20% for SLEAP.

For each camera sequence, we computed mean pixel error over matched visible predictions (Supplementary Fig. 2d). Median sequence errors were 5.06 pixels for maDLC, 5.22 for EthoPACER and 6.78 for SLEAP in two-mouse recordings, and 8.36, 9.14 and 17.61 pixels in five-mouse recordings.

Across the five anatomical regions, EthoPACER achieved the highest PCK10 on the head, core, limbs, paws and tail (Supplementary Fig. 2e). Clip-level median PCK10 across the 18 recordings reached 84.22% on the head, 87.76% on the core, 87.28% on the limbs, 64.77% on the paws and 66.68% on the tail for EthoPACER, compared with 77.95%, 79.05%, 67.70%, 62.96% and 43.23% for maDLC and 60.58%, 66.29%, 61.19%, 39.23% and 46.97% for SLEAP.

Partitioning all annotated keypoints by localization outcome separated displaced detections from missing predictions (Supplementary Fig. 2f). By projecting persistent 3D states into each camera view, EthoPACER output coordinates for 100% of annotated keypoints in both group sizes, placing 90.52% of two-mouse and 68.81% of five-mouse predictions within 10 pixels and the remaining 9.48% and 31.19% beyond 10 pixels. By contrast, maDLC missed 9.11% and 22.43% of annotated keypoints in two- and five-mouse recordings, and SLEAP left 8.55% and 15.89% unmatched or missing. Across all 16 keypoints, sequence-level median errors for EthoPACER ranged from 5.16 pixels at the neck to 10.74 pixels at the tail tip, compared with 3.78 to 12.98 pixels for maDLC and 7.46 to 38.62 pixels for SLEAP (Supplementary Fig. 2g). In the example frame shown in Supplementary Fig. 2h, compared with maDLC and SLEAP, EthoPACER preserved complete individual poses under dense overlap without missing keypoints, severely distorting individual poses or swapping identities.

**Supplementary Fig. 1.**
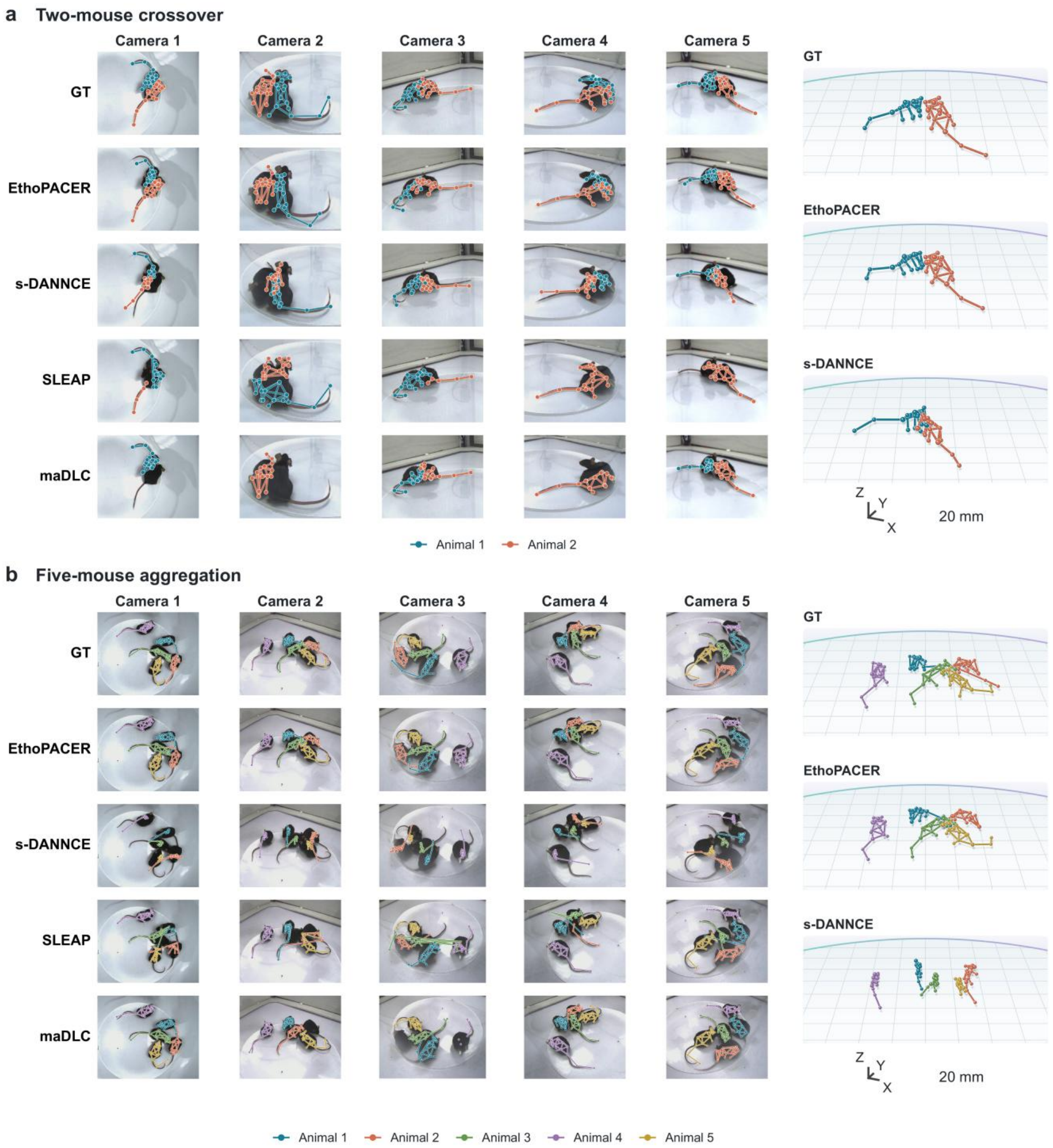
Multi-view method comparison during close contact. **a,b**, Representative multi-view 2D predictions and reconstructed 3D skeletons during close contact in frame 856 of two-mouse clip 2M-5 in **a** and frame 15 of five-mouse clip 5M-1 in **b**. The grids on the left compare manual ground-truth annotations labeled GT with predictions from EthoPACER, s-DANNCE, SLEAP and maDLC across camera views 1 to 5, which correspond to C0 to C4 in Fig. 1. The column on the right shows the corresponding 3D skeletons for GT, EthoPACER and s-DANNCE. Each arm of the X, Y and Z coordinate triad represents 20 mm. Skeleton colors identify individuals matched to the manual reference across views.

**Supplementary Fig. 2.**
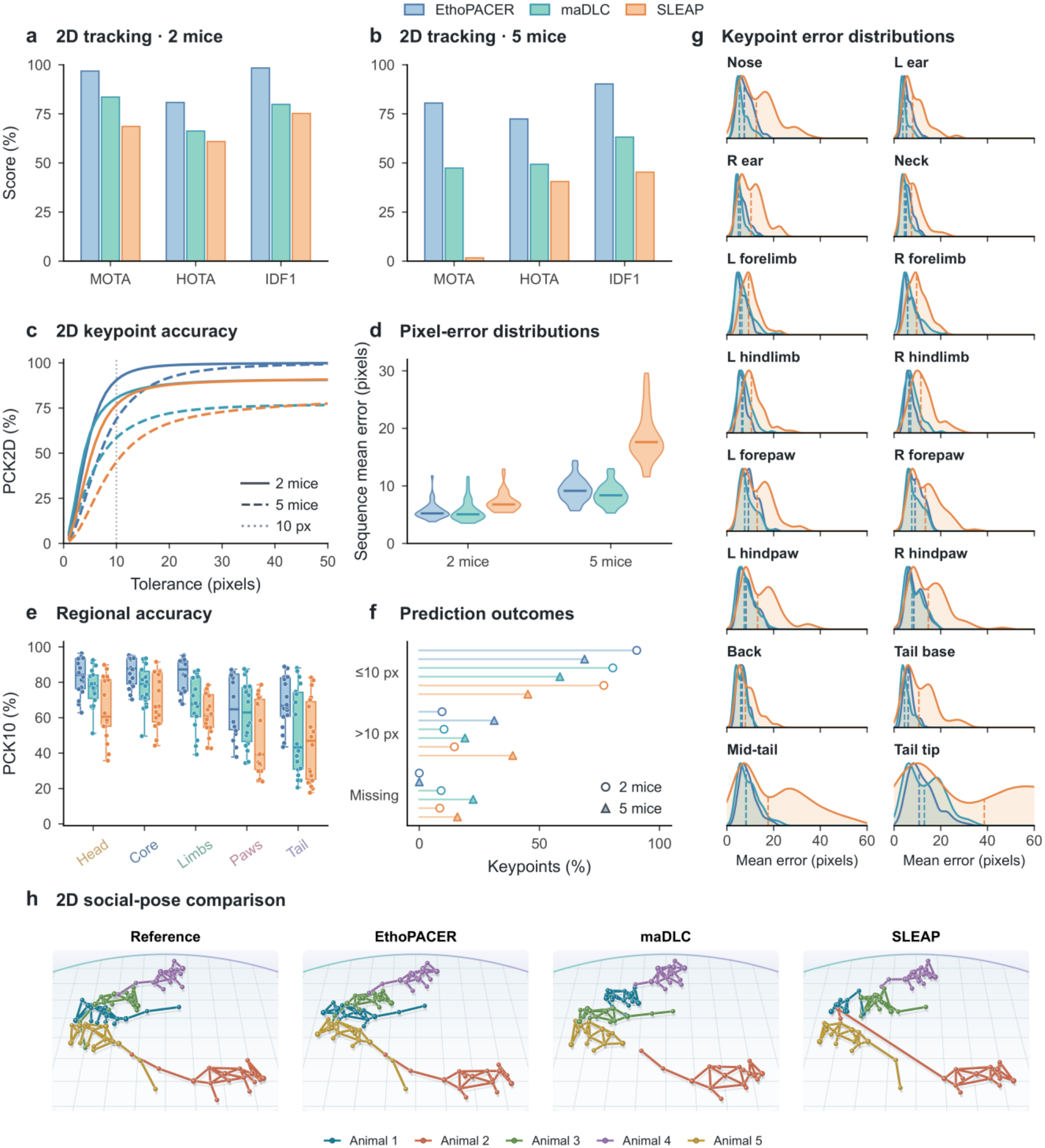
Two-dimensional pose and tracking accuracy. EthoPACER’s 2D tracks are projections of its multi-view 3D estimates, whereas SLEAP and maDLC provide single-view tracks. **a,b**, Pooled MOTA, HOTA and IDF1 scores for two mice in **a** and five mice in **b**. **c**, PCK2D across pixel tolerances. Solid and dashed lines denote two and five mice, respectively. The vertical dotted line marks 10 pixels. **d**, Violin plots of mean pixel error for matched visible predictions across 40 two-mouse and 50 five-mouse camera sequences per method. Horizontal lines mark medians. **e**, PCK10 for five anatomical regions. Boxes span the interquartile range and inner lines mark medians. Whiskers extend to the most extreme observations within 1.5 interquartile ranges of each quartile. Points represent the 18 benchmark clips. **f**, Proportions of 936,000 two-mouse and 238,800 five-mouse annotated keypoints per method localized within 10 pixels, displaced by more than 10 pixels, or unmatched or missing. Circles and triangles denote two and five mice, respectively. **g**, Peak-normalized kernel density estimates of sequence-level mean pixel error for each of the 16 keypoints across 90 camera sequences per method. Vertical dashed lines mark medians. **h**, Representative 2D keypoints and skeletons during social contact in camera 5 at frame 34 of five-mouse clip 5M-5. Colors indicate identities matched to the manual reference.

